# ScaleST: Predicting Spatial Gene Expression at and Beyond Spot Resolution from Histology

**DOI:** 10.64898/2026.12.13.773541

**Authors:** Xudong He, Shumin Li, Yushan Qiu, Zexuan Zhu

**Author notes:** Corresponding authors: Shumin Li; Zexuan Zhu. These authors contributed equally to this work (Xudong He, Shumin Li).

## Abstract

Spatial transcriptomics offers a molecular view of tissue heterogeneity, but its cost and spatial sampling constrain widespread use. Predicting gene expression directly from routine histology offers a promising alternative, yet producing accurate spot-level estimates and finer-resolution maps remains challenging when only spot-level measurements are available for training. Here, we present ScaleST, a unified framework for spot-level and super-resolution spatial gene expression prediction from hematoxylin and eosin (H&E) images. ScaleST integrates fine-grained morphology with surrounding tissue architecture through attention over an expanded neighborhood, producing contextualized representations that are decoded into gene expression maps on an 8 *µ*m grid. The model learns these maps under spot-level supervision by matching predictions averaged within each measured spot to observed expression. Task-specific postprocessing then promotes spatial consistency in spot predictions and suppresses background expression in super-resolution maps. For spot-level prediction, ScaleST improved mean Pearson correlation coefficients (PCCs) by 14.4–16.2% relative to the strongest baseline in each cohort, across three breast cancer and cutaneous squamous cell carcinoma cohorts comprising 35 patients and 116 tissue sections. For super-resolution prediction, ScaleST recovered fine-resolution expression patterns in both in-sample reconstruction and out-of-sample prediction, achieving a mean PCC of 0.375 and structural similarity index (SSIM) of 0.496 in the latter setting, compared with 0.351 and 0.226 for iStar, respectively. Predicted expression maps further supported spatial-domain identification, cell-type composition inference and cell-type annotation, achieving 60.7% cell type annotation agreement compared with 47.3% for iStar in the in-sample setting. Together, these results highlight ScaleST as a framework for spatial gene expression prediction and fine-resolution molecular characterization of tissue architecture from routine histology.

## Introduction

Spatial transcriptomics (ST) links gene expression measurements to their locations within tissues, providing a critical molecular lens on the tumor microenvironment and tissue heterogeneity [1–3]. However, high experimental costs and persistent trade-offs between spatial resolution and gene coverage continue to restrict the widespread use of ST across large cohorts. In contrast, routine hematoxylin and eosin (H&E) histology images are widely available and preserve both cellular morphology and broader tissue architecture. Supported by growing paired ST–histology resources [4] and pathology foundation models [5, 6], predicting spatial gene expression directly from routine histology has emerged as a promising computational route to extending molecular tissue profiling.

Early approaches, such as ST-Net [7] process individual spot patches independently, ignoring spatial relationships across the tissue. Subsequent methods have incorporated spatial context through graph networks and multi-view fusion [8–11], cross-modal alignment [12, 13], generative modeling [14, 15], or pathology foundation models [16]. Despite these advances, two challenges remain in capturing the spatial organization of histological images. First, effectively modeling spatial relationships among neighboring tissue regions is important for incorporating broader tissue context into local expression predictions. For example, HisToGene [17] employs a vision transformer with absolute positional embeddings to model spatial dependencies among spots, but does not explicitly encode their pairwise relative spatial relationships. Second, many methods summarize an image patch into a single vector, without explicitly preserving the spatial arrangement of fine-grained morphological features within the patch. While such representations are suitable for predicting a single expression profile per spot, they provide a less direct basis for recovering spatial variation in gene expression at finer resolutions.

To overcome these limitations, we present ScaleST, a unified framework for spatial gene expression prediction at both spot and super-resolution levels from H&E images. ScaleST reformulates histology-based spatial gene expression prediction from single-vector spot regression to spatially resolved dense expression decoding. Rather than representing each histological patch solely by a pooled feature vector, ScaleST preserves intra-patch two-dimensional spatial features extracted by a pathology foundation model on a unified physical grid, naturally maintaining both fine-grained local morphological arrangements and relative spatial adjacency across patches. Meanwhile, a Halo Transformer models relative spatial relationships among neighboring patches over an expanded tissue region, integrating local morphological details with broader microenvironmental context. These complementary representations are fused and decoded into dense gene expression maps at 8 *µ*m resolution. During training, predictions within each spot’s physical footprint are averaged and matched to measured expression, enabling fine-resolution expression learning using only spot-level supervision. At inference, ScaleST predicts expression directly from H&E images through two task-specific modes but based on the shared representation: ScaleST-Spot generates spatially smoothed spot-level expression predictions, whereas ScaleST-SR produces 8 *µ*m background-suppressed super-resolution gene expression maps.

We evaluated ScaleST for spot-level prediction using patient-held-out splits across 116 tissue sections from 35 patients in HER2ST, STNet, and cutaneous squamous cell carcinoma (cSCC) cohorts, using cohort-specific panels of 1,000 highly variable genes. Compared against 12 related methods, ScaleST improved the mean Pearson correlation coefficient (PCC) by 14.4–16.2% relative to the strongest baseline in each cohort. We further evaluated super-resolution prediction using the human breast cancer (HBC) dataset with Xenium-derived high-resolution expression maps as references. ScaleST demonstrated improved spatial structural agreement in both in-sample reconstruction and cross-section prediction between adjacent sections from the same patient, achieving a cross-section mean PCC of 0.375 and structural similarity index (SSIM) of 0.496, compared with 0.351 and 0.226 for iStar [18]. Beyond expression prediction, ScaleST-derived expression maps supported spatial-domain identification, cell-type composition deconvolution, and cell-type annotation. In the in-sample setting, cell-type annotation reached 60.7% agreement versus 47.3% for iStar. Together, these findings highlight the potential of ScaleST for spatial gene expression prediction and downstream molecular characterization of tissue architecture at and beyond spot resolution from routine histology.

## Methods

### Overview of ScaleST

We developed ScaleST, a unified framework for predicting spatial gene expression from H&E images at both spot and super-resolution levels using spot-level supervision (Fig. 1). ScaleST incorporates three main methodological components: (i) a morphology–context representation that integrates fine-grained features from a pretrained pathology foundation model [5, 6] with broader tissue context modeled by a Halo Transformer; (ii) a spot-supervised spatial learning strategy that generates dense 8 *µ*m expression maps by matching spatially aggregated predictions to measured spot expression; and (iii) resolution-specific inference and postprocessing strategies, combining spatial smoothing for spot-level prediction with gene-specific background suppression calibrated from out-of-fold predictions for super-resolution mapping.

**Figure 1.**
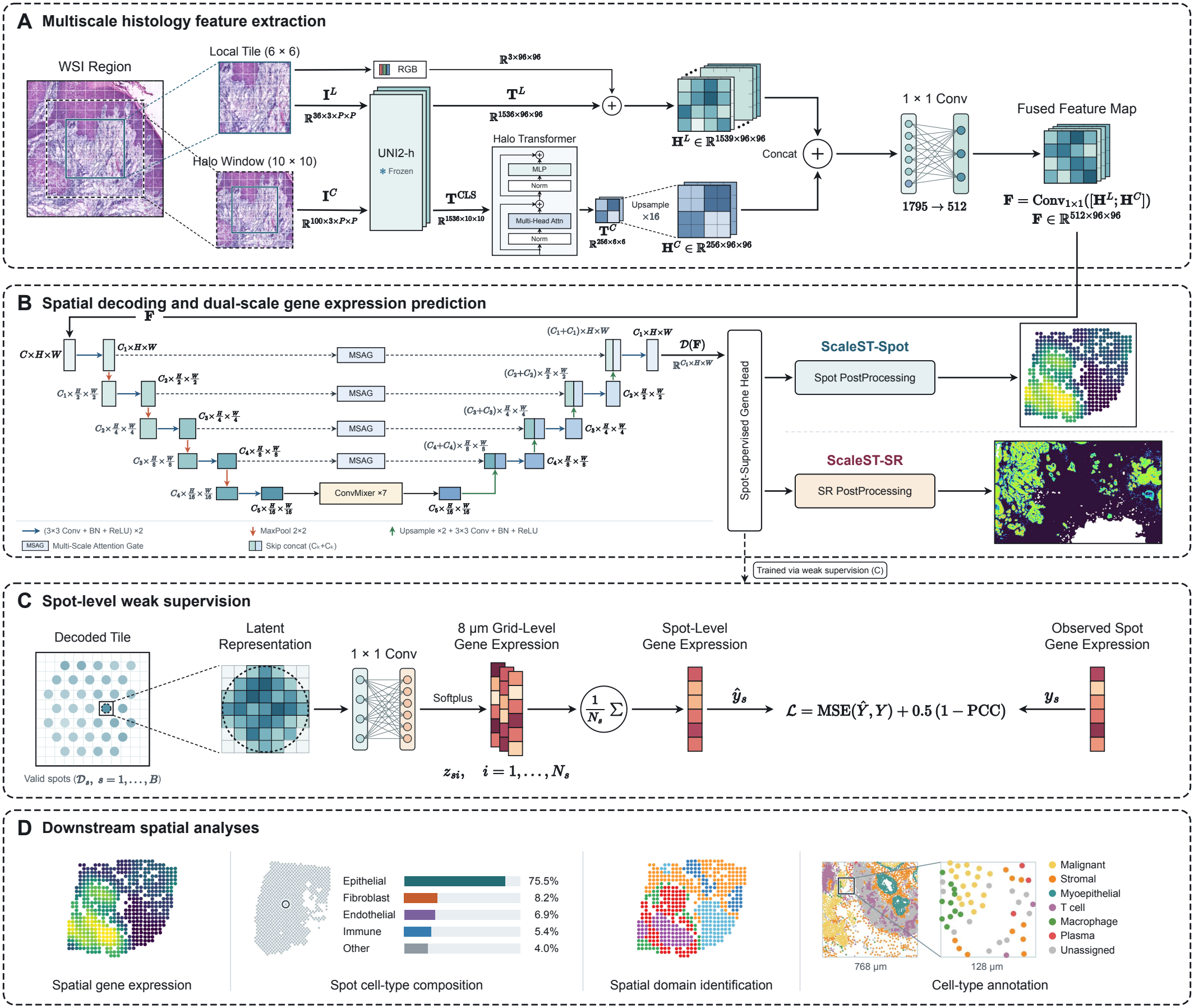
Overview of the ScaleST framework. **A**, Frozen UNI2-h and Halo Transformer modules extract and fuse local morphology and surrounding tissue context. **B**, A modified U-Net [19] decodes fused features into 8 *µ*m expression maps, followed by resolution-specific postprocessing for spot-level (ScaleST-Spot) and super-resolution (ScaleST-SR) prediction. **C**, During training, predictions averaged within each measured spot are supervised against observed expression using a joint MSE and PCC loss. **D**, Downstream spatial analyses supported by ScaleST predictions and learned representations.

Once trained, ScaleST predicts expression from histology without requiring measured spatial transcriptomics data at inference. The shared framework supports conventional spot-level expression prediction (ScaleST-Spot) and fine-resolution spatial expression mapping (ScaleST-SR). Its predicted expression maps can further support downstream analyses, including spatial-domain identification, spot-level cell-type deconvolution, and fine-resolution cell-type annotation (Fig. 1D).

### Physical scale alignment and multiscale histological representations

To eliminate physical resolution differences across sections and sequencing platforms, we map each histology image together with spot centers and radii onto a standardized physical coordinate system based on its native pixel size, such that each spatial token of the frozen UNI2-h encoder [5, 6] corresponds to an 8 × 8 *µ*m grid cell (Fig. 1A). At this unified scale, each section is partitioned with 50% overlap into central tiles composed of 6 × 6 patches (corresponding to an *H* × *W* = 96 × 96 output grid), and expanded outward by two patch layers on each side to form a 10 × 10-patch Halo context window.

The frozen UNI2-h encoder simultaneously extracts 16 × 16 spatial tokens and one CLS token (each of dimension 1,536) for every patch in the window: the spatial tokens capture cell-level local morphology within each patch, whereas the CLS tokens summarize broader tissue semantics across patches.

### Integration of local morphology and tissue context

In the local branch, spatial tokens from the central tile are arranged according to their spatial layout into a feature map aligned with the *H* × *W* output grid and concatenated channel-wise with per-cell mean RGB values normalized to [0, 1], yielding a local representation **H**^*L*^ that preserves intra-patch morphological variation.

In the Halo context branch, the CLS tokens of all patches in the window are linearly projected to a lower dimension, combined with two-dimensional relative-position embeddings, and passed through a single-layer multi-head self-attention Transformer to model inter-patch spatial relationships while excluding out-of-bounds patches via an attention mask (Fig. 1A). Only the context tokens corresponding to the central tile are retained and upsampled according to patch spatial coverage to align with the *H* × *W* grid, yielding the surrounding-microenvironment representation **H**^*C*^.

Finally, the two branch feature maps are concatenated along the channel dimension and compressed by a 1 × 1 convolution into a unified morphology–context representation (*C* = 512):

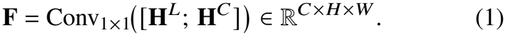

### Spatial expression decoding

ScaleST employs a modified U-Net [19] as the spatial decoder *D* to decode the fused features **F** into spatial gene expression maps (Fig. 1B). Its five-level encoder extracts multiscale features via convolutions and max-pooling; the bottleneck stacks multiple ConvMixer blocks (residual depthwise and pointwise convolutions) to integrate spatial and channel information; and the four-stage decoder incorporates multi-scale attention gates (MSAGs) in skip connections, combining parallel pointwise, standard and dilated convolutions to modulate shallow features through residual gating.

The decoder outputs a high-resolution latent representation *D* (**F**) aligned with the target grid, which is mapped by a gene-regression head consisting of a 1 × 1 convolution and a Softplus activation into nonnegative expression maps for *G* target genes:

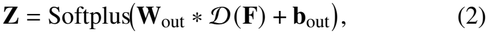

Where 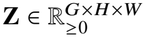, ∗ denotes 1 × 1 two-dimensional convolution, **W**_out_ and **b**_out_ are the regression-head parameters, and each output channel corresponds to a target gene in the dataset’s gene panel.

### Spot-supervised learning of fine-resolution expression maps

ScaleST predicts gene expression on an 8 *µ*m grid, whereas the training data provide expression measurements only at spot resolution. To bridge this resolution difference, we apply spot-level mean aggregation, averaging the predicted expression values within each measured spot and comparing them with the corresponding spot-level measurements (Fig. 1C). Let Ω_*i*_ = {*u* : ∥**x**_*u*_ − **s**_*i*_∥_2_ ≤ *r*_*i*_} denote the set of grid cells within the assigned tile covered by spot *i* with center **s**_*i*_ and radius *r*_*i*_ (where **x**_*u*_ is the center of grid cell *u*). The predicted expression of gene *g* at spot *i* is

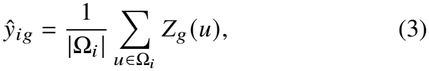

where *Z*_*g*_ (*u*) denotes the predicted value of gene *g* at grid cell *u* in **Z**.

During training, all spots across the tiles in a mini-batch (*B* spots in total) are pooled to jointly optimize mean squared error (MSE) and a batch-level per-gene Pearson correlation loss:

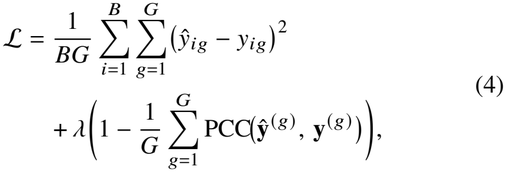

where *y*_*ig*_ is the measured expression, **ŷ** ^(*g*)^, **y**^(*g*)^ ∈ ℝ ^*B*^ are the predicted and measured vectors of gene *g* across the *B* pooled spots in the batch, and *λ* = 0.5 balances the two terms.

### Resolution-specific inference and postprocessing

ScaleST employs two resolution-specific inference strategies (Fig. 1B).

For spot-level prediction, ScaleST-Spot uses the same spot-level mean aggregation in Eq. (3) to obtain spot expression vectors **ŷ**_*i*_ ∈ ℝ^*G*^, followed by spatial Gaussian KNN smoothing independently within each section to suppress spot-level prediction noise:

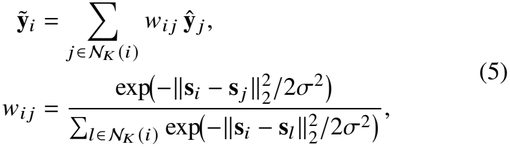

where *N*_*K*_ (*i*) is the set of *K* = 8 nearest neighbors within the section (including spot *i* itself), and the Gaussian bandwidth *σ* is set to *α* = 1.5 times the median nearest-neighbor distance within that section (Supplementary Table 7).

For super-resolution prediction, ScaleST-SR runs inference across all tissue-covering tiles, crops valid output regions at midpoints between overlapping tiles, and stitches them into a whole-section 8 *µ*m expression map. To suppress diffuse background noise, training-domain spots are randomly partitioned into five folds; each fold is excluded from supervision in turn to generate out-of-fold (OOF) predictions 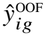. For each gene *g*, the *q*-th quantile (*q* = 0.98) of OOF predictions at zero-valued labels defines the gene-specific threshold *τ*_*g*_ for hard-threshold truncation:

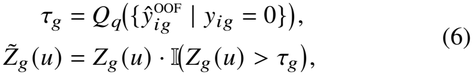

where I (·) is the indicator function (Supplementary Table 7).

### Datasets, training settings and evaluation protocols

Spot-level benchmarks comprised three independent cohorts: HER2ST (8 patients, 36 sections), STNet (23 patients, 68 sections) and cSCC (4 patients, 12 sections) [1, 2, 7] (Supplementary Table 1). An HVG1000 gene panel was constructed independently for each cohort after shared-gene intersection, nonzero-expression filtering, total-count normalization and log-transformation, with sections treated as batches. Following ST-Net [7], training labels were restricted to the cohort panel and subjected to total-count normalization, log-transformation and neighborhood mean smoothing to mitigate experimental noise. The super-resolution benchmark used the human breast cancer (HBC) dataset (sections S1R1 and S1R2, 313 genes [3]), where Xenium molecule counts were aggregated into pseudo-Visium spots (55 *µ*m diameter, 100 *µ*m center spacing) for supervision, scaled following EGN [20], and evaluated against Xenium-derived 8 *µ*m expression maps.

**Table 1.** Spatial gene expression prediction. **A**, Spot prediction on cSCC, HER2ST and STNet. **B**, HBC super-resolution. In A, PCC_ALL_, MAE and MSE are evaluated on the full HVG1000 panel. PCC_SVG_ is evaluated on a cohort-defined subset of 100 genes ranked by median Moran’s I across sections within that panel. Complete results are reported in Supplementary Tables 2–5.

| **A Spot prediction** |  |  |  |  |  |  |  |  |  |  |  |  |
|  | **cSCC** |  |  |  | **HER2ST** |  |  |  | **STNet** |  |  |  |
| Method | PCC<sub>ALL</sub>↑ | PCC<sub>SVG</sub>↑ | MAE↓ | MSE↓ | PCC<sub>ALL</sub>↑ | PCC<sub>SVG</sub>↑ | MAE↓ | MSE↓ | PCC<sub>ALL</sub>↑ | PCC<sub>SVG</sub>↑ | MAE↓ | MSE↓ |
|---|---|---|---|---|---|---|---|---|---|---|---|---|
| ST-Net | 0.1396 | 0.1687 | 0.5233 | 0.4935 | 0.1468 | 0.1646 | 0.5239 | 0.5290 | 0.1095 | 0.1186 | 0.4853 | 0.4460 |
| EGN | 0.1789 | 0.2146 | 0.4935 | 0.5364 | 0.1652 | 0.1989 | 0.5910 | 0.7409 | 0.1183 | 0.1622 | 0.5519 | 0.5665 |
| BLEEP | 0.1015 | 0.1363 | 0.5240 | 0.5795 | 0.1029 | 0.1129 | 0.5287 | 0.6063 | 0.0700 | 0.0898 | 0.5238 | 0.5639 |
| iStar | 0.1241 | 0.1663 | 0.5498 | 0.6018 | 0.0918 | 0.1176 | 0.5201 | 0.5702 | 0.0657 | 0.0916 | 0.5168 | 0.5413 |
| IGI-DL | 0.1280 | 0.1466 | 0.5448 | 0.5583 | 0.1215 | 0.1252 | 0.5136 | 0.5346 | 0.0810 | 0.0915 | 0.5027 | 0.5007 |
| TRIPLEX | 0.2082 | 0.2897 | 0.5507 | 0.5958 | 0.1936 | 0.2438 | 0.4865 | 0.4983 | 0.1181 | 0.1909 | 0.4986 | 0.4919 |
| mclSTExp | 0.1529 | 0.1917 | 0.5185 | 0.4932 | 0.1227 | 0.1463 | 0.5031 | 0.5148 | 0.0894 | 0.1195 | 0.4931 | 0.4773 |
| MERGE | 0.1798 | 0.2676 | 0.5254 | 0.5396 | 0.1403 | 0.1885 | 0.4930 | 0.5060 | 0.1007 | 0.1418 | 0.5023 | 0.4912 |
| STFlow | 0.2199 | 0.3086 | 0.5523 | 0.5795 | 0.1716 | 0.1993 | 0.4922 | 0.4974 | 0.0901 | 0.1169 | 0.5143 | 0.5250 |
| HiST | 0.1759 | 0.1774 | 0.5263 | 0.5062 | 0.1952 | 0.1991 | 0.5266 | 0.5294 | 0.1402 | 0.1496 | **0.4743** | **0.4385** |
| HiFusion | 0.1832 | 0.2275 | **0.4873** | **0.4702** | 0.1678 | 0.1510 | 0.5487 | 0.6216 | 0.1226 | 0.1691 | 0.4880 | 0.4518 |
| Path2Space | 0.1871 | 0.2291 | 0.5368 | 0.5137 | 0.0929 | 0.1414 | 0.5064 | 0.5015 | 0.0791 | 0.1210 | 0.4850 | 0.4531 |
| **ScaleST** | **0.2527** | **0.3342** | 0.4923 | 0.4858 | **0.2267** | **0.2942** | **0.4649** | **0.4468** | **0.1604** | **0.2338** | 0.4789 | 0.4580 |
| **B HBC super-resolution** |  |  |  |  |  |  |  |  |  |  |  |  |
|  | **In-sample** |  | **Out-of-sample** |  |  |  |  |  |  |  |  |  |
| Method | PCC↑ | SSIM↑ | PCC↑ | SSIM↑ |  |  |  |  |  |  |  |  |
| **ScaleST** | 0.3978 | **0.5364** | **0.3750** | **0.4963** |  |  |  |  |  |  |  |  |
| iStar | **0.4015** | 0.2774 | 0.3506 | 0.2258 |  |  |  |  |  |  |  |  |
| Pixel2Gene | 0.3662 | 0.2679 | 0.3098 | 0.2011 |  |  |  |  |  |  |  |  |
| XFuse | 0.2060 | 0.2280 | 0.2273 | 0.1372 |  |  |  |  |  |  |  |  |

**Bold**: best; underlined: second best.

Excluding the frozen UNI2-h encoder, all trainable modules were jointly optimized with AdamW (learning rate and weight decay of 10^−4^, batch size of 2 tiles, random seed fixed at 42). HER2ST and cSCC used eight-fold and four-fold leave-one-patient-out cross-validation, respectively, and STNet used eight-fold patient-grouped cross-validation; all spot-level models were trained for 50 epochs. HBC was evaluated under both in-section reconstruction (trained and evaluated on S1R2 at epoch 50) and cross-section prediction (trained on S1R1 and evaluated on S1R2 at epoch 20).

For spot-level prediction, we reported PCC, Spearman correlation, MAE, MSE and RMSE on each cohort’s HVG1000 panel, and further examined correlation on two biologically focused subsets: the top 100 spatially variable genes ranked by median Moran’s I across sections within each cohort (SVG100), and the intersections of each cohort panel with published breast cancer and cSCC signature gene sets [21, 22]. For HBC super-resolution prediction, each method was compared against Xenium-derived 8 *µ*m reference maps over the tissue region: both predicted and reference maps underwent per-gene spatial min–max normalization before computing mean PCC, Spearman correlation, SSIM (over the tissue region with background set to zero), MAE, MSE and RMSE across all 313 genes.

### Implementation details of related methods

We reproduced 12 baseline methods for spot-level gene expression prediction in HER2ST, cSCC and STNet using publicly available implementations. Within each cohort, all methods used the same HVG1000 gene panel, expression label preprocessing and patient-level outer training and test splits. We retained each method’s training objective and main inference procedure, adapting the output dimensions and data interfaces to the gene panel and input data as needed. We evaluated each method on the spots for which it produced valid predictions.

**ST-Net** [7] used an ImageNet-pretrained DenseNet-121 to predict spot expression by regression. We trained the model using SGD with a learning rate of 10^−6^, momentum of 0.9 and a batch size of 32. Within each outer training set, we used four-fold cross-validation across patients for HER2ST and STNet and three-fold cross-validation for cSCC. During validation, we averaged the predictions from eight rotations and reflections of each spot image patch. We selected the epoch from 1 to 50 that minimized the total squared error across inner validation folds, then refit the model on the full outer training set for the selected number of epochs.

**EGN** [20] used morphologically similar reference spots to predict expression at each target spot. We used AdamW with a learning rate of 5 × 10^−4^ and a batch size of 32. We updated the learning rate after each batch using a cosine restart schedule with warmup and evaluated the model at epoch 50.

**BLEEP** [12] learned a shared embedding for images and expression profiles through contrastive learning. We split the spots in each outer training set into training and validation sets in an 80:20 ratio. We trained the model for four epochs using AdamW with a learning rate of 10^−3^ and a batch size of 256, selecting the model with the lowest validation contrastive loss. At inference, we retrieved the 50 reference spots with the highest cosine similarity from the outer training set and averaged their expression profiles.

**iStar** [18] used a frozen HIPT encoder to extract features from spot image patches and a feedforward network to regress spot expression directly in the spot-level comparison. We trained the model for 400 epochs using Adam with a learning rate of 10^−4^ and used one prespecified model per outer fold.

**IGI-DL** [23] jointly modeled graphs of cell nuclei and histology images. We used Adam with a learning rate of 2 × 10^−4^ and a batch size of 512. Both training and validation graphs came from the outer training set. We trained for up to 300 epochs, stopping after 30 consecutive epochs without improvement in validation loss and retaining the model with the lowest validation loss.

**TRIPLEX** [9] combined image features from the target spot, its neighborhood and the whole slide. We trained the model in mixed precision using AdamW with a learning rate of 10^−4^ and a batch size of 128. We evaluated the model at epoch 50 using an inference batch size of 1.

**mclSTExp** [24] aligned image features with expression representations that incorporated spatial coordinates. We used Adam with a learning rate of 10^−4^ and a batch size of 128 and evaluated the model at epoch 90. At inference, we retrieved reference spots from the outer training set by cosine similarity in the embedding space, using 600 spots for cSCC and 200 each for HER2ST and STNet. We averaged their expression profiles with weights inversely proportional to the squared embedding distances.

**MERGE** [10] trained a convolutional encoder and a multilevel graph network in two stages. Both stages used Adam, with learning rates of 5 × 10^−5^ and 10^−3^, respectively. We trained the convolutional encoder for 15 epochs and the graph network for 401 epochs following the schedule in the original implementation. We used one training run with a fixed random seed per outer fold.

**STFlow** [15] extracted image features with UNI v1 and predicted expression by flow matching with a spatial Transformer. We used Adam with a learning rate of 5 × 10^−4^ and a batch size of 2 and evaluated the model at epoch 50. We generated one prediction per test section using the five sampling time points from the original implementation.

**HiST** [25] arranged features from a frozen CTransPath encoder into a two-dimensional feature map according to spot coordinates. We used Adam with a batch size of 1 and reduced the learning rate from 10^−3^ to 10^−5^ by cosine annealing. We evaluated the model at epoch 50.

**HiFusion** [11] combined multiscale morphological features within each spot with information from the surrounding tissue. We used Adam with a batch size of 32 and evaluated the model at epoch 50. The initial learning rate was 10^−3^ for HER2ST and cSCC and 3 × 10^−4^ for STNet.

**Path2Space** [16] trained a multilayer perceptron on features from a frozen CTransPath encoder. We used Adam with a learning rate of 10^−4^ and a batch size of 32. We performed cross-validation across patients within each outer training set, using the mean per-gene PCC on the validation set for early stopping. We trained each inner-fold model for up to 100 epochs and stopped training after 10 consecutive epochs without improvement. We retained each model’s parameters at the end of training and averaged the models’ predictions on the outer test set.

In the HBC super-resolution experiments, **iStar** [18] used hierarchical HIPT features and a feedforward network to predict expression on a fine grid. We trained the model for 400 epochs. **Pixel2Gene** [26] combined HIPT features extracted at multiple scales and spatial offsets with RGB information to reconstruct fine-grid expression. We trained each fold’s model for 600 epochs. Both methods used Adam with a learning rate of 10^−4^ and minimized the mean squared error between the average fine-grid prediction within each spot and the corresponding simulated Visium spot expression. **XFuse** [27] modeled raw spot counts under a negative-binomial likelihood using a deep convolutional fusion network at an image scale factor of 0.15, trained for 20,000 epochs with Adam at a learning rate of 3 × 10^−4^.

### Downstream spatial analyses

Spot-level cell-type composition in cSCC was inferred using STRIDE [28] and the accompanying single-cell reference [2]. Measured and predicted expression underwent the same processing and were used to infer weights for five cell types with a reference constructed from training donors in each patient-held-out fold. Using weights inferred from measured expression as the reference, we calculated PCC for each cell type across spots. Section-level PCCs were averaged equally within each patient and then equally across patients.

For spatial-domain analysis, predicted expression in each HER2ST section was clustered using K-means, with the number of clusters set to the number of classes among valid expert annotations; the resulting domains were compared with these annotations. In cSCC, spatial domains were constructed separately from cell-type composition with neighborhood features and from multigene expression. Cluster centers, together with standardization and PCA for the expression branch, were fitted on training sections. Measured and predicted expression from test sections were processed through the same pipeline to assign domain labels, with measured-expression domains serving as the reference. For HBC, predicted expression was generated using a model trained on S1R1, spatially smoothed and jointly clustered across both sections. These domains were compared with those inferred from measured Xenium expression. Domain agreement was evaluated using the adjusted Rand index (ARI) and normalized mutual information (NMI).

HBC cell-type annotation used cell locations defined by registered Xenium cell segmentation. Images were resampled with grid shifts aligned to registered Xenium cell centroids, and local and Halo features were re-extracted for inference using the corresponding in-section or cross-section model and OOF thresholds. Cell-centered predicted expression and measured cellular expression were restricted to 307 common genes and processed by total-count normalization and log1p transformation. Using paired Flex single-cell data as the reference, the same scClassify model [29] assigned cell-type labels to both inputs. Predicted annotations were evaluated against labels derived from measured expression. We reported label agreement, macro-F1 averaged equally over eight cell types, and coverage defined as the proportion assigned a specific cell type.

## Results

### ScaleST improves spot-level gene expression prediction across breast cancer cohorts

To evaluate the ability of ScaleST to predict spatial gene expression in unseen patients, we benchmarked its performance on two independent breast cancer cohorts, HER2ST and STNet, comprising 36 and 68 tissue sections from 8 and 23 patients, respectively. Under patient-held-out evaluation, ScaleST achieved mean PCCs of 0.2267 and 0.1604 across 1,000 highly variable genes, outperforming the strongest baseline, HiST, with 0.1952 and 0.1402, respectively (Table 1; Fig. 2A,B; Supplementary Fig. 1). ScaleST also achieved the highest PCC on SVG100 in HER2ST and STNet (0.2942 and 0.2338, respectively; Table 1).

**Figure 2.**
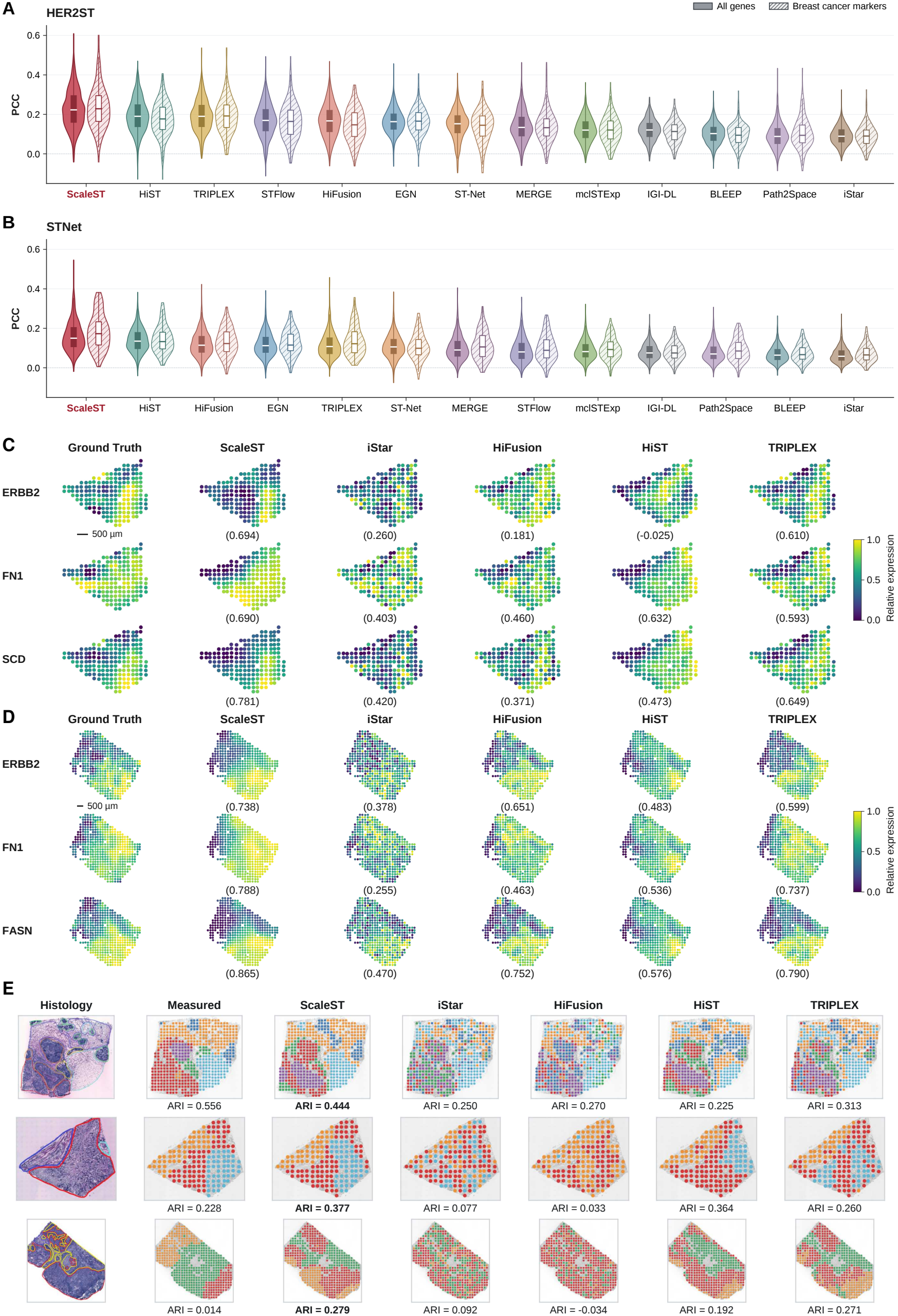
Spatial expression prediction in breast-cancer cohorts. **A**,**B**, Per-gene PCC distributions in HER2ST (**A**) and STNet (**B**) across HVG1000 (solid, left) and breast cancer signature subsets (hatched, right; *n* = 166 and *n* = 126), ordered by descending mean PCC on all genes. Boxes show median and interquartile range (whiskers, 1.5 × IQR). **C**,**D**, Measured and predicted expression of representative genes in HER2ST SPA140 (**C**) and STNet BC23508/SPA67 (**D**), with per-gene PCCs shown below (scale bars, 500 *µ*m). **E**, Spatial domains compared against expert histology annotations in HER2ST H1, C1 and E1; bold denotes the highest ARI among prediction methods.

To examine whether these improvements translated into biologically relevant spatial patterns, we examined the breast cancer signature gene collection compiled by Huang et al. [21]. Of these, 166 and 126 genes overlapped with the HER2ST and STNet panels, respectively. ScaleST achieved mean PCCs of 0.2339 and 0.1823 on these subsets, exceeding 0.1946 for TRIPLEX in HER2ST and 0.1438 for HiST in STNet, the strongest baselines for the respective comparisons (Fig. 2A,B).

To further investigate whether ScaleST captured the spatial heterogeneity of breast cancer-associated gene expression,we compared predicted and measured expression maps for representative genes (Fig. 2C,D). *ERBB2*, which encodes the HER2 receptor [30], showed regional expression differences in HER2ST section SPA140 and STNet section SPA67 from patient BC23508. ScaleST preserved the main high-expression regions and their contrast with surrounding lower-expression regions, with PCCs of 0.694 and 0.738, respectively. Spatial correspondence was also observed for *FN1*, which encodes the extracellular matrix protein fibronectin [31], and for *SCD* and *FASN*, which participate in fatty acid desaturation and synthesis, respectively [32, 33]. In SPA67, higher *ERBB2* and *FASN* expression was concentrated mainly in the lower part of the section, whereas *FN1* was enriched mainly in the middle and upper regions. These distinct distributions were retained in the predictions, indicating that ScaleST recovered regional expression patterns of genes with different biological functions. We next investigated whether ScaleST-derived expression could preserve spatial tissue organization beyond individual gene patterns. To this end, we compared expression-derived spatial partitions with expert histological annotations [1] in HER2ST sections H1, C1 and E1 (Fig. 2E). In H1, the predicted partitions largely preserved the spatial separation of adipose tissue on the right, breast glands and connective tissue in the upper region, and tumor-associated regions in the lower left. However, regions annotated as carcinoma in situ and invasive cancer remained partly mixed in the predicted partitions. ScaleST achieved adjusted Rand indices (ARIs) of 0.4439, 0.3769 and 0.2791 in H1, C1 and E1, respectively, the highest among the five prediction methods displayed for each section. These findings suggest that ScaleST-predicted expression can help identify spatial tissue domains that correspond to histological features. Discrimination among some finer pathological compartments nevertheless remained limited.

### ScaleST captures tumor-associated expression and spatial organization in cSCC

To further evaluate ScaleST in a distinct cancer setting, we assessed its spot-level prediction performance in cSCC using patient-held-out evaluations. ScaleST achieved the highest mean PCC for overall HVG1000 expression prediction in this setting, reaching 0.2527 compared with 0.2199 for STFlow and 0.2082 for TRIPLEX (Table 1; Fig. 3A). On SVG100, ScaleST likewise achieved the highest PCC (0.3342; Table 1). For the 86 genes overlapping a published tumor-upregulated gene collection [22] (Fig. 3A), ScaleST reached a mean PCC of 0.2708, exceeding 0.2542 for STFlow, the best-performing baseline.

**Figure 3.**
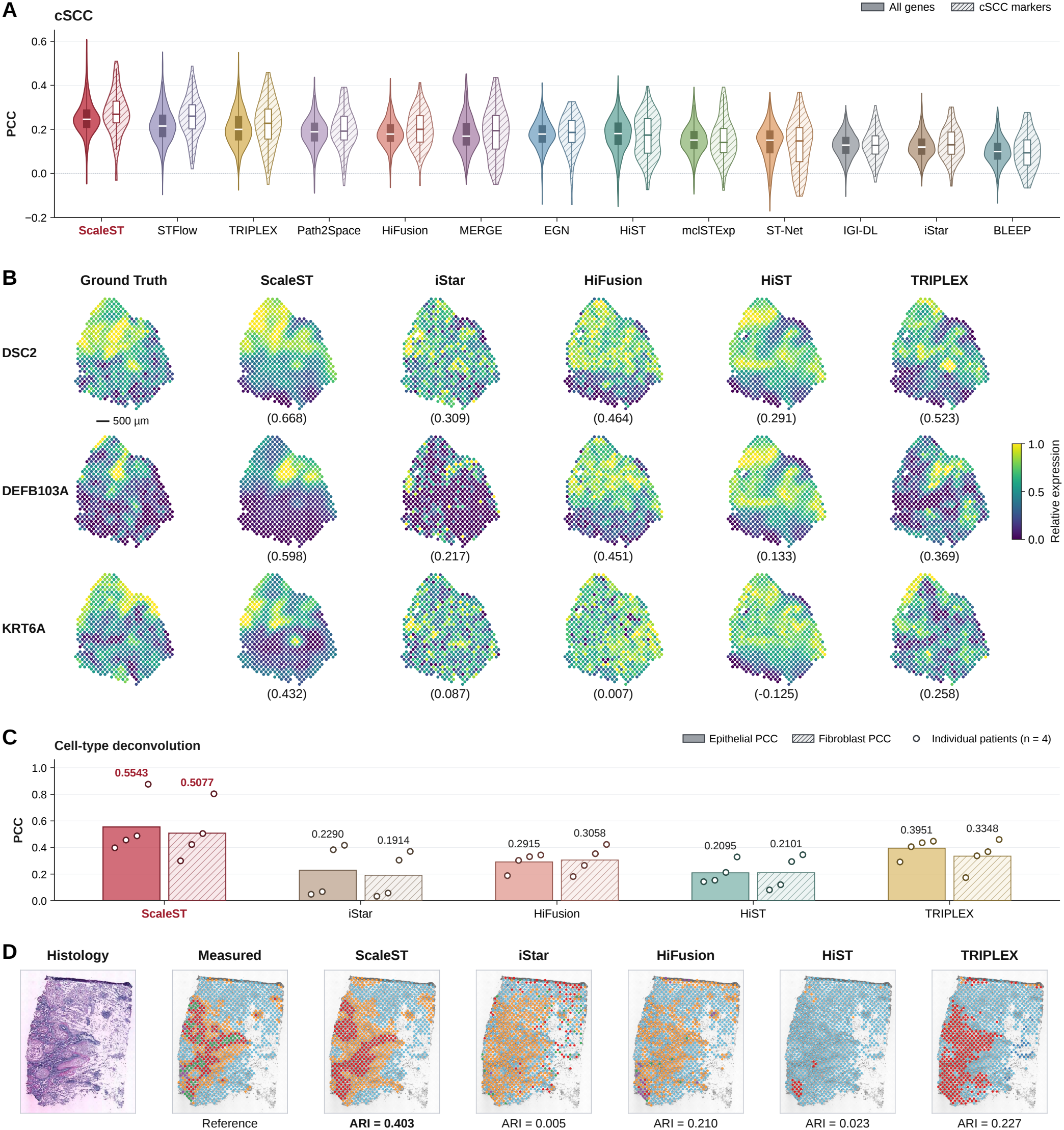
cSCC expression prediction and spatial characterization. **A**, Gene-wise PCC distributions in cSCC across 1,000 highly variable genes (solid, left) and their 86-gene intersection with the Bailey et al. tumor-upregulated collection (cSCC markers; hatched, right) across four held-out patients. Methods are ordered by descending mean PCC on all genes. Box and whisker definitions follow **Fig. 2. B**, Measured and predicted expression of DSC2, DEFB103A and KRT6A in NCBI770. **C**, STRIDE-inferred epithelial (solid) and fibroblast (hatched) proportion PCCs across 8,265 common spots (bars: four-patient macro means; open circles: individual held-out patients, *n* = 4). **D**, Expression-derived spatial domains in NCBI763 (981 common spots). Cluster colors are matched to the measured-expression reference for visualization only; bold indicates the highest ARI.

We then examined whether ScaleST could recover the spatial distributions of functionally relevant genes in cSCC (Fig. 3B). In section NCBI770, *DSC2*, involved in epithelial cell–cell adhesion [34], and *KRT6A*, associated with wound repair [35], showed higher expression in the upper tissue region, a pattern largely reproduced by ScaleST. Similarly, ScaleST captured the localized enrichment of *DEFB103A*, which encodes the antimicrobial peptide human *β*-defensin 3 [36]. PCCs for *DSC2* and *DEFB103A* reached 0.668 and 0.598, respectively. These examples support the recovery of spatial expression patterns for genes associated with epithelial adhesion, repair and defense.

To evaluate the utility of predicted expression for spot-level cell-type deconvolution, we applied STRIDE [28], separately to predicted and measured expression and compared the inferred cell-type proportions across 8,265 common spots. Using measured-expression-derived estimates as the reference, ScaleST achieved patient-macro PCCs of 0.5543 for epithelial cells and 0.5077 for fibroblasts, outperforming the compared methods (Fig. 3C). These results suggest that ScaleST-predicted expression retains information useful for downstream spot-level cell-type deconvolution.

We further assessed the utility of predicted expression for spatial domain identification by comparing domains inferred through expression-based clustering in cSCC section NCBI763. ScaleST reproduced several major contiguous regions observed in the measured-expression reference, although some local boundaries differed. Quantitatively, ScaleST achieved an ARI of 0.4028, exceeding 0.2268 for TRIPLEX and other compared methods (Fig. 3D). A complementary analysis of spatial domains derived from STRIDE-inferred cell-type composition also showed higher agreement for ScaleST than for the compared methods (Supplementary Fig. 3). This result suggests that ScaleST captures regional expression differences relevant to identifying spatially distinct tissue domains.

### Super-resolution reconstruction and downstream spatial analyses in HBC

We next investigated whether ScaleST could recover fine-resolution spatial gene expression patterns from histology using only spot-level supervision. To this end, we used the HBC dataset [3], comprising sections S1R1 and S1R2 profiled by Xenium for 313 genes. Xenium molecule counts were aggregated into simulated spots for training, and Xenium-derived 8 *µ*m expression maps served as evaluation references. We considered two settings: in-sample reconstruction to recover fine-resolution expression within the training section, and out-of-sample prediction to evaluate expression prediction in a different section using only its histology image.

In the in-sample reconstruction setting, ScaleST achieved a mean PCC of 0.3978, comparable to iStar’s 0.4015 (higher than 0.3662 for Pixel2Gene and 0.2060 for XFuse), while achieving a substantially higher structural similarity index (SSIM) of 0.5364, compared with 0.2774 for iStar, 0.2679 for Pixel2Gene and 0.2280 for XFuse (Fig. 4A; Table 1). For out-of-sample prediction, models were trained on S1R1 and evaluated on S1R2. ScaleST achieved the highest PCC and SSIM among the four compared methods, at 0.3750 and 0.4963, respectively, exceeding iStar (0.3506 and 0.2258), Pixel2Gene (0.3098 and 0.2011) and XFuse (0.2273 and 0.1372; Fig. 4B; Table 1). These results highlight ScaleST’s ability to recover fine-resolution spatial expression patterns under both settings, with particularly pronounced improvements in spatial structural similarity.

**Figure 4.**
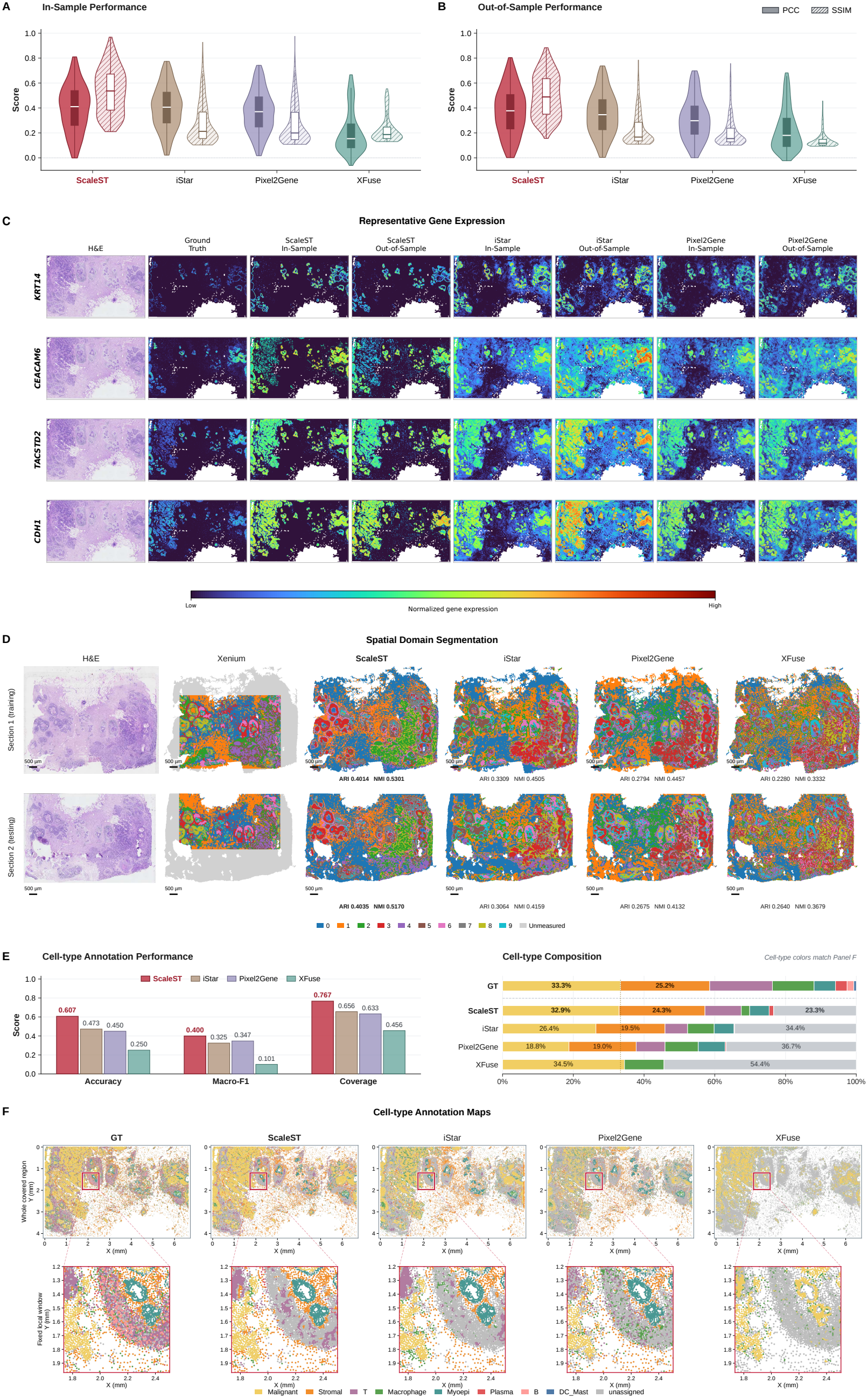
Super-resolution expression and downstream spatial analyses in HBC. **A**,**B**, Per-gene PCC (solid) and SSIM (hatched) across four methods for S1R2 in-sample (**A**) and S1R1-to-S1R2 out-of-sample (**B**) prediction on HBC313; box definitions follow **Fig. 2. C,** Representative 8 *µ*m expression maps for ScaleST, iStar, Pixel2Gene and the Xenium reference. **D**, Model-derived spatial domains compared with Xenium expression partitions in S1R1 and S1R2 (scale bars, 500 *µ*m). **E**, S1R2 in-sample cell-type annotation metrics (left) and cell-type composition (right; colors as in **F**) across *n* = 77,971 common cells. **F**, Full-section S1R2 cell-type maps and 768 × 768 *µ*m zoomed views.

We further examined the predicted spatial distributions of representative genes, associated with epithelial cell identity and adhesion, including *KRT14, CEACAM6, TACSTD2* and *CDH1* [37–40]. ScaleST recovered localized ring-shaped regions of *KRT14* enrichment and captured regional expression patterns of the other genes. Compared with iStar and Pixel2Gene, ScaleST produced more spatially confined expression patterns with substantially reduced diffuse background signals, particularly in regions with low reference expression. Although some predicted high-expression regions were more extensive than those in the reference, the overall spatial distributions were better preserved. Postprocessing comparisons (Table 2B; Supplementary Table 7) also showed that background suppression increased SSIM while slightly reducing PCC, indicating that spatial structural agreement and expression correlation provide different evaluation perspectives.

**Table 2.** Ablation study of ScaleST design choices and resolution-specific postprocessing. **A**, Model component and training-objective ablation on raw spot predictions in cSCC HVG1000. **B**, Postprocessing ablation for spot-level Gaussian KNN smoothing in cSCC and super-resolution OOF Q98 background suppression in HBC out-of-sample prediction. Complete postprocessing results across all cohorts are reported in Supplementary Table 7.

| **A Model component and objective ablation (cSCC HVG1000, Raw)** |  |  |  |  |  |  |
| Variant | PCC<sub>ALL</sub>↑ | PCC<sub>SVG</sub>↑ | MAE↓ | MSE↓ |  |  |
|---|---|---|---|---|---|---|
| **Full (Raw)** | **0.2462** | **0.3207** | **0.4925** | **0.4933** |  |  |
| w/o Local | 0.2436 | 0.3196 | 0.5060 | 0.5227 |  |  |
| w/o RGB | 0.2405 | 0.3170 | 0.5089 | 0.5119 |  |  |
| w/o Halo | 0.2389 | 0.2760 | 0.5088 | 0.5202 |  |  |
| w/o Softplus | 0.2289 | 0.3046 | 0.5125 | 0.5288 |  |  |
| w/o PCC loss | 0.2241 | 0.3077 | 0.5142 | 0.5209 |  |  |
| w/o MSE loss | 0.2417 | 0.3115 | 0.5987 | 1.2686 |  |  |
| **B Resolution-specific postprocessing ablation** |  |  |  |  |  |  |
| Task / Dataset | Variant | PCC<sub>ALL</sub>↑ | PCC<sub>SVG</sub>↑ | MAE↓ | MSE↓ | SSIM↑ |
| Spot (cSCC) | Raw | 0.2462 | 0.3207 | 0.4925 | 0.4933 | — |
| Spot (cSCC) | **+ Gaussian KNN** | **0.2527** | **0.3342** | **0.4923** | **0.4858** | — |
| SR (HBC, Out-of-sample) | Raw | **0.3926** | — | 0.1547 | 0.0409 | 0.1473 |
| SR (HBC, Out-of-sample) | **+ OOF Q98** | 0.3750 | — | **0.0785** | **0.0286** | **0.4963** |

In A, **bold** denotes best and underlined denotes second best; in B, **bold** denotes the better value within each task.

Beyond gene expression reconstruction, we investigated whether ScaleST’s predicted expression could support spatial-domain identification. By clustering predicted expression and comparing the resulting domains with Xenium expression-derived partitions, ScaleST achieved adjusted Rand indices (ARIs) of 0.4014 and 0.4035 in S1R1 and S1R2, respectively, compared with 0.3309 and 0.3064 for iStar, 0.2794 and 0.2675 for Pixel2Gene, and 0.2280 and 0.2640 for XFuse (Fig. 4D). Normalized mutual information was also higher in both sections (Supplementary Table 6A). These results indicate that ScaleST-predicted expression contains information useful for distinguishing tissue regions.

We next evaluated the utility of super-resolution expression predictions for cell-type annotation. Using the same pretrained scClassify model [29], we annotated cells based on predicted and measured expression, with measured-expression-derived annotations serving as the reference. Among 77,971 common evaluation cells in S1R2 under the in-sample setting, ScaleST achieved 60.68% agreement, compared with 47.27% for iStar, 44.99% for Pixel2Gene and 25.04% for XFuse (Fig. 4E). ScaleST also achieved a higher macro-F1 score (0.3997 versus 0.3467 for the strongest baseline) and assigned cell types to 76.65% of cells, compared with 45.63–65.61% for the other methods. The cell-type composition analysis further showed that ScaleST closely reproduced the proportion of malignant cells inferred from measured expression (32.9% versus 33.3%), whereas iStar and Pixel2Gene underestimated this population (18.8–26.4%) and XFuse left 54.4% of cells unassigned (Fig. 4E). However, discrepancies remained for other cell types, indicating that the overall cellular composition was not fully recovered for all methods. Additionally, ScaleST maintained the highest annotation agreement under out-of-sample prediction (Supplementary Fig. 2; Supplementary Table 6B).

To examine the spatial distribution of these annotations, we compared cell-type maps for the full section (Fig. 4F). ScaleST broadly reproduced the distributions of major cell populations, including malignant and stromal cells. A closer examination of representative tissue regions showed that ScaleST preserved the ring-shaped organization of myoepithelial cells and the spatial distribution of malignant cells, although some cells remained unassigned. These observations complement the quantitative improvements in annotation agreement and coverage (Fig. 4E), highlighting the potential of ScaleST-derived expression for fine-resolution tissue characterization.

### Ablation analysis of ScaleST design choices

To clarify how individual architectural choices contribute to ScaleST before any postprocessing, we evaluated ablated models on raw spot-level predictions in the cSCC cohort (Table 2A). Removing the local branch (UNI2-h spatial tokens together with per-cell RGB values) and removing the Halo context branch revealed a clear division of labor. Excluding the local branch primarily increased regression error while leaving spatially variable gene correlation nearly unchanged, whereas removing Halo context produced the sharpest decline in PCC_SVG_ across all variants, falling from 0.3207 to 0.2760. Thus, local features anchor expression amplitude within each spot, whereas inter-patch context governs broader spatial expression variation. Removing explicit RGB values alone caused a consistent yet milder decline across metrics, indicating that direct color cues play a secondary role complementary to frozen foundation features. In contrast, replacing Softplus with an unconstrained linear output degraded both correlation and error substantially and introduced 6.65% negative predictions, demonstrating that a nonnegative output domain prevents unphysical negative overshoot in sparse, low-expression regions.

Ablating the joint training objective further highlighted the complementary roles of magnitude and correlation supervision (Table 2A). Training with MSE alone (*w/o PCC loss*) led to the lowest PCC_ALL_ among all variants, dropping to 0.2241 while also increasing prediction error, consistent with regression losses favoring smooth mean estimates over cross-spot spatial contrast. Conversely, optimizing only the correlation term (*w/o MSE loss*) preserved most of the spatial ranking but suffered severe amplitude drift because Pearson correlation is invariant to affine rescaling, inflating MAE to 0.5987 and more than doubling MSE to 1.2686. Combining both terms therefore anchors absolute expression scale while preserving gene-wise spatial correlation.

We next examined how resolution-specific postprocessing operates across spot-level and super-resolution inference (Table 2B; Supplementary Table 7). Across all three spot-level cohorts, Gaussian KNN smoothing yielded modest, consistent gains in correlation and error, confirming that spot-level accuracy is governed primarily by the raw disk-aggregated predictions rather than neighborhood smoothing. By contrast, dense 8 *µ*m expression maps lack spot-level spatial averaging and retain diffuse low-level background signals across unexpressed tissue areas (Fig. 4C). In HBC out-of-sample prediction, applying training-domain OOF Q98 background suppression more than tripled SSIM from 0.1473 to 0.4963 and cut MAE nearly in half, while incurring only a slight decrease in PCC from 0.3926 to 0.3750, with the same pattern observed under in-sample reconstruction. Together, these ablations separate the complementary contributions of morphology–context representations, nonnegative decoding, joint supervision and task-matched inference.

## Discussion

In this study, we developed ScaleST as a unified framework for predicting spatial gene expression from histology at both spot and finer resolutions. Unlike conventional spot-wise prediction approaches, ScaleST learns dense spatial expression maps by integrating fine-grained morphological features with broader tissue context, while using only spot-level measurements for supervision. This design enables both conventional spot-level prediction and super-resolution mapping within a shared framework.

Importantly, ScaleST further incorporates resolution-specific postprocessing strategies to address the distinct challenges of these tasks. Spatial smoothing promotes consistency among neighboring spot predictions, whereas gene-specific background suppression, calibrated through out-of-fold predictions, reduces spurious expression signals in fine-resolution maps. Ablation analyses further confirmed the complementary contributions of local morphology, Halo context, nonnegative output constraints, joint MSE and PCC supervision, and both resolution-specific postprocessing steps. By combining context-aware spatial representations, spot-level supervision and tailored inference strategies, ScaleST provides a practical approach to spatial gene expression prediction from routine histology.

Beyond prediction accuracy, ScaleST offers opportunities to characterize tissue heterogeneity through histology-derived molecular profiles. The recovery of tumor-associated expression patterns and the ability to support spatial-domain identification, spot-level cell-type deconvolution and fine-resolution cell-type annotation illustrate the potential of predicted expression for downstream biological analyses. Such capabilities could complement experimental spatial transcriptomics by extending molecular characterization to tissue sections without measured gene expression data.

A promising direction is to extend ScaleST from independently trained cohort-specific models to joint training across diverse tissue types, patients and spatial transcriptomics platforms. Learning shared morphology–expression relationships across datasets, together with broader gene coverage and further validation on independent high-resolution datasets, could improve model transferability and expand the utility of histology-based spatial molecular profiling.

## Data availability

We obtained the histology images and spatial gene expression data for HER2ST, STNet and cSCC from HEST-1k [4]. Access to the HEST-1k files requires a Hugging Face account and acceptance of the repository terms. The original HER2ST data and histopathology annotations are available from Zenodo [1]. The STNet data are available from Mendeley Data, version 5 [7]. The cSCC spatial transcriptomics data and single-cell RNA-sequencing reference are available from the Gene Expression Omnibus (GEO) under accessions GSE144239 and GSE144236, respectively [2].

For HBC [3], the Xenium measurements and corresponding H&E images for sections S1R1 and S1R2 are available under GEO accessions GSM7780153 and GSM7780154, respectively. The matched Flex single-cell reference is available under accession GSM7782698. We derived the pseudo-Visium spot counts used for training and the 8 *µ*m expression grids used for evaluation from the Xenium measurements.

## Code availability

ScaleST was implemented in Python. Its source code is publicly available on GitHub at https://github.com/LikeAPhoenix/ScaleST-paper.

## Acknowledgements

This work was supported by the Intelligent Computing Center of Shenzhen University.

## Author contributions

Z.Z. and S.L. conceived the study. X.H. and S.L. designed the methodology. X.H. implemented ScaleST and performed all benchmarking experiments and downstream analyses under the supervision of S.L. and Z.Z. X.H. and S.L. drafted the manuscript. Y.Q. provided input on the analyses and, together with Z.Z., reviewed and revised the manuscript. All authors read and approved the final manuscript.

## References

[1] Alma Andersson, Ludvig Larsson, Linnea Stenbeck, et al. Spatial deconvolution of HER2-positive breast cancer delineates tumor-associated cell type interactions. Nature Communications, 12:6012, 2021. doi: 10.1038/s41467-021-26271-2.

[2] Andrew L. Ji, Adam J. Rubin, Kim Thrane, et al. Multimodal analysis of composition and spatial architecture in human squamous cell carcinoma. Cell, 182(2):497–514.e22, 2020. doi: 10.1016/j.cell.2020.05.039.

[3] Amanda Janesick, Robert Shelansky, Andrew D. Gottscho, et al. High resolution mapping of the tumor microenvironment using integrated single-cell, spatial and in situ analysis. Nature Communications, 14:8353, 2023. doi: 10.1038/s41467-023-43458-x.

[4] Guillaume Jaume, Paul Doucet, Andrew H. Song, Ming Y. Lu, Cristina Almagro-Pérez, Sophia J. Wagner, Anurag J. Vaidya, Richard J. Chen, Drew F. K. Williamson, Ahrong Kim, and Faisal Mahmood. HEST-1k: A dataset for spatial transcriptomics and histology image analysis. In Advances in Neural Information Processing Systems, volume 37, pages 53798–53833, 2024. doi: 10.52202/079017-1704. URL https://proceedings.neurips.cc/paper_files/paper/2024/hash/60a899cc31f763be0bde781a75e04458-Abstract-Datasets_and_Benchmarks_Track.html.

[5] Richard J. Chen, Tong Ding, Ming Y. Lu, Drew F. K. Williamson, et al. Towards a general-purpose foundation model for computational pathology. Nature Medicine, 30 (3):850–862, 2024. doi: 10.1038/s41591-024-02857-3.

[6] Mahmood Lab. UNI2-h: Model card. https://huggingface.co/MahmoodLab/UNI2-h. Accessed 26 October 2026.

[7] Bryan He, Ludvig Bergenstråhle, Linnea Stenbeck, et al. Integrating spatial gene expression and breast tumour morphology via deep learning. Nature Biomedical Engineering, 4(8):827–834, 2020. doi: 10.1038/s41551-020-0578-x.

[8] Yuansong Zeng, Zhuoyi Wei, Weijiang Yu, Rui Yin, Yuchen Yuan, Bingling Li, Zhonghui Tang, Yutong Lu, and Yuedong Yang. Spatial transcriptomics prediction from histology jointly through Transformer and graph neural networks. Briefings in Bioinformatics, 23(5):bbac297, 2022. doi: 10.1093/bib/bbac297.

[9] Youngmin Chung, Ji Hun Ha, Kyeong Chan Im, and Joo Sang Lee. Accurate spatial gene expression prediction by integrating multi-resolution features. In Proceedings of the IEEE/CVF Conference on Computer Vision and Pattern Recognition, pages 11591–11600, 2024. URL https://arxiv.org/abs/2403.07592.

[10] Aniruddha Ganguly, Debolina Chatterjee, Wentao Huang, Jie Zhang, Alisa Yurovsky, Travis Steele Johnson, and Chao Chen. MERGE: Multi-faceted hierarchical graph-based GNN for gene expression prediction from whole slide histopathology images. In Proceedings of the IEEE/CVF Conference on Computer Vision and Pattern Recognition, 2025. URL https://arxiv.org/abs/2412.02601.

[11] Ziqiao Weng, Yaoyu Fang, Jiahe Qian, Xinkun Wang, Lee A. D. Cooper, Weidong Cai, and Bo Zhou. HiFusion: Hierarchical intra-spot alignment and regional context fusion for spatial gene expression prediction from histopathology. In Proceedings of the AAAI Conference on Artificial Intelligence, 2026. URL https://arxiv.org/abs/2511.12969.

[12] Ronald Xie, Kuan Pang, Sai W. Chung, Catia T. Perciani, Sonya A. MacParland, Bo Wang, and Gary D. Bader. Spatially resolved gene expression prediction from H&E histology images via bi-modal contrastive learning. In Advances in Neural Information Processing Systems, 2023. URL https://proceedings.neurips.cc/paper_files/paper/2023/hash/df656d6ed77b565e8dcdfbf568aead0a-Abstract-Conference.html.

[13] Weiqing Chen, Pengzhi Zhang, Tu N Tran, Yiwei Xiao, Shengyu Li, Vrutant V. Shah, Hao Cheng, Kristopher W. Brannan, Keith Youker, Li Lai, Longhou Fang, Yu Yang, Nhat-Tu Le, Jun-ichi Abe, Shu-Hsia Chen, Qin Ma, Ken Chen, Qianqian Song, John P. Cooke, and Guangyu Wang. A visual–omics foundation model to bridge histopathology with spatial transcriptomics. Nature Methods, 22(7):1568–1582, 2025. doi: 10.1038/s41592-025-02707-1.

[14] Sichen Zhu, Yuchen Zhu, Molei Tao, and Peng Qiu. Diffusion generative modeling for spatially resolved gene expression inference from histology images. In The Thirteenth International Conference on Learning Representations, 2025. URL https://openreview.net/forum?id=FtjLUHyZAO.

[15] Tinglin Huang, Tianyu Liu, Mehrtash Babadi, Wengong Jin, and Zhitao Ying. Scalable generation of spatial transcriptomics from histology images via whole-slide flow matching. In Proceedings of the 42nd International Conference on Machine Learning, volume 267 of Proceedings of Machine Learning Research, pages 25550–25565. PMLR, 2025. URL https://proceedings.mlr.press/v267/huang25t.html.

[16] Eldad D. Shulman, Emma M. Campagnolo, Roshan Lodha, et al. AI-predicted spatial transcriptomics unlocks breast cancer biomarkers from pathology. Cell, 189, 2026. doi: 10.1016/j.cell.2026.04.023.

[17] Minxing Pang, Kenong Su, and Mingyao Li. Leveraging information in spatial transcriptomics to predict super-resolution gene expression from histology images in tumors. bioRxiv, 2021. doi: 10.1101/2021.11.28.470212.

[18] Daiwei Zhang, Amelia Schroeder, Hanying Yan, et al. Inferring super-resolution tissue architecture by integrating spatial transcriptomics with histology. Nature Biotechnology, 42:1372–1377, 2024. doi: 10.1038/s41587-023-02019-9.

[19] Fenghe Tang, Lingtao Wang, Chunping Ning, Min Xian, and Jianrui Ding. CMU-Net: A strong ConvMixer-based medical ultrasound image segmentation network. In 2023 IEEE 20th International Symposium on Biomedical Imaging (ISBI), pages 1–5. IEEE, 2023. doi: 10.1109/ISBI53787.2023.10230609.

[20] Yan Yang, Md. Zakir Hossain, Eric A. Stone, and Shafin Rahman. Exemplar guided deep neural network for spatial transcriptomics analysis of gene expression prediction. In Proceedings of the IEEE/CVF Winter Conference on Applications of Computer Vision, pages 5028–5037, 2023. doi: 10.1109/WACV56688.2023.00501.

[21] Shujun Huang, Leigh Murphy, and Wayne Xu. Genes and functions from breast cancer signatures. BMC Cancer, 18: 473, 2018. doi: 10.1186/s12885-018-4388-4.

[22] Peter Bailey, Rachel A. Ridgway, Patrizia Cammareri, et al. Driver gene combinations dictate cutaneous squamous cell carcinoma disease continuum progression. Nature Communications, 14:5211, 2023. doi: 10.1038/s41467-023-40822-9.

[23] Ruitian Gao, Xin Yuan, Yanran Ma, et al. Harnessing TME depicted by histological images to improve cancer prognosis through a deep learning system. Cell Reports Medicine, 5:101536, 2024. doi: 10.1016/j.xcrm.2024.101536.

[24] Wenwen Min, Zhiceng Shi, Jun Zhang, Jun Wan, and Changmiao Wang. Multimodal contrastive learning for spatial gene expression prediction using histology images. Briefings in Bioinformatics, 25(6):bbae551, 2024. doi: 10.1093/bib/bbae551.

[25] Wei Li, Dong Zhang, Eryu Peng, Shijun Shen, Hamid Alinejad-Rokny, Yao Liu, Junke Zheng, Cizhong Jiang, and Youqiong Ye. HiST: Histological images reconstruct tumor spatial transcriptomics via multiscale fusion deep learning. Advanced Science, 13:e14351, 2026. doi: 10.1002/advs.202514351.

[26] Sicong Yao, Amelia Schroeder, Shunzhou Jiang, Soyoung Im, Jeong Hwan Park, Bernhard Dumoulin, Tae Hyun Hwang, Katalin Susztak, and Mingyao Li. Pixel2Gene enables histology-guided reconstruction and prediction of spatial gene expression. bioRxiv, 2026. doi: 10.64898/2026.02.21.707168.

[27] Ludvig Bergenstråhle, Bryan He, Joseph Bergenstråhle, et al. Super-resolved spatial transcriptomics by deep data fusion. Nature Biotechnology, 40(4):476–479, 2022. doi: 10.1038/s41587-021-01075-3.

[28] Dongqing Sun, Zhaoyang Liu, Taiwen Li, Qiu Wu, and Chenfei Wang. STRIDE: accurately decomposing and integrating spatial transcriptomics using single-cell RNA sequencing. Nucleic Acids Research, 50(7):e42, 2022. doi: 10.1093/nar/gkac150.

[29] Yingxin Lin, Yue Cao, Hani Jieun Kim, Agus Salim, Terence P. Speed, David M. Lin, Pengyi Yang, and Jean Yee Hwa Yang. scClassify: sample size estimation and multiscale classification of cells using single and multiple reference. Molecular Systems Biology, 16(6):e9389, 2020. doi: 10.15252/msb.20199389.

[30] Hyun-Soo Cho, Karen Mason, Kasra X. Ramyar, et al. Structure of the extracellular region of HER2 alone and in complex with the Herceptin Fab. Nature, 421(6924): 756–760, 2003. doi: 10.1038/nature01392.

[31] Karin Wang, Fei Wu, Bo Ri Seo, et al. Breast cancer cells alter the dynamics of stromal fibronectin-collagen interactions. Matrix Biology, 60–61:86–95, 2017. doi: 10.1016/j.matbio.2016.08.001.

[32] Barrie Peck, Zachary T. Schug, Qifeng Zhang, et al. Inhibition of fatty acid desaturation is detrimental to cancer cell survival in metabolically compromised environments. Cancer & Metabolism, 4:6, 2016. doi: 10.1186/s40170-016-0146-8.

[33] F. P. Kuhajda, K. Jenner, F. D. Wood, et al. Fatty acid synthesis: a potential selective target for antineoplastic therapy. Proceedings of the National Academy of Sciences of the United States of America, 91(14):6379–6383, 1994. doi: 10.1073/pnas.91.14.6379.

[34] Svitlana Kurinna, Matthias Schäfer, Paola Ostano, et al. A novel Nrf2-miR-29-desmocollin-2 axis regulates desmosome function in keratinocytes. Nature Communications, 5:5099, 2014. doi: 10.1038/ncomms6099.

[35] Benjamin A. Nanes, Kushal Bhatt, Evgenia Azarova, Divya Rajendran, Sabahat Munawar, Tadamoto Isogai, Kevin M. Dean, and Gaudenz Danuser. Shifts in keratin isoform expression activate motility signals during wound healing. Developmental Cell, 59(20):2759–2771.e11, 2024. doi: 10.1016/j.devcel.2024.06.011.

[36] Andreas Bayer, Justus Lammel, Mersedeh Tohidnezhad, et al. The antimicrobial peptide human beta-defensin-3 is induced by platelet-released growth factors in primary keratinocytes. Mediators of Inflammation, 2017:6157491, 2017. doi: 10.1155/2017/6157491.

[37] Brijesh Kumar, Mayuri Prasad, Poornima Bhat-Nakshatri, et al. Normal breast-derived epithelial cells with luminal and intrinsic subtype-enriched gene expression document inter-individual differences in their differentiation cascade. Cancer Research, 78(17):5107–5123, 2018. doi: 10.1158/0008-5472.CAN-18-0509.

[38] National Center for Biotechnology Information. CEA-CAM6 CEA cell adhesion molecule 6 [Homo sapiens (human)]. https://www.ncbi.nlm.nih.gov/gene/4680. NCBI Gene, Gene ID: 4680. Accessed 11 November 2026.

[39] National Center for Biotechnology Information. TACSTD2 tumor associated calcium signal transducer 2 [Homo sapiens (human)]. https://www.ncbi.nlm.nih.gov/gene/4070. NCBI Gene, Gene ID: 4070. Accessed 11 November 2026.

[40] National Center for Biotechnology Information. CDH1 cadherin 1 [Homo sapiens (human)]. https://www.ncbi.nlm.nih.gov/gene/999. NCBI Gene, Gene ID: 999. Accessed 11 November 2026.

