## Supplementary Information for "ScaleST: Predicting Spatial Gene Expression at and Beyond Spot Resolution from Histology"


#### Supplementary Figures

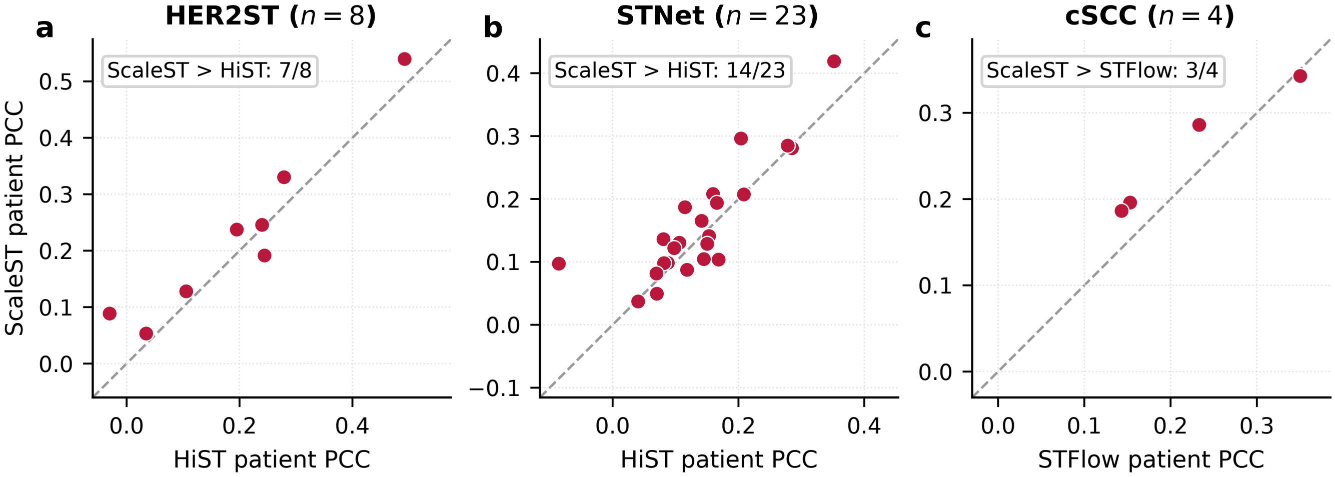


**Supplementary Fig. 1. Patient-level spot prediction across three cohorts.** Each point denotes one held-out patient in **a**, HER2ST ($n = 8$); **b**, STNet ($n = 23$); and **c**, cSCC ($n = 4$), comparing ScaleST against the strongest baseline by cohort mean PCC (HiST or STFlow). Dashed diagonals indicate equal PCC, and inset ratios show the fraction of patients where ScaleST outperformed the baseline.

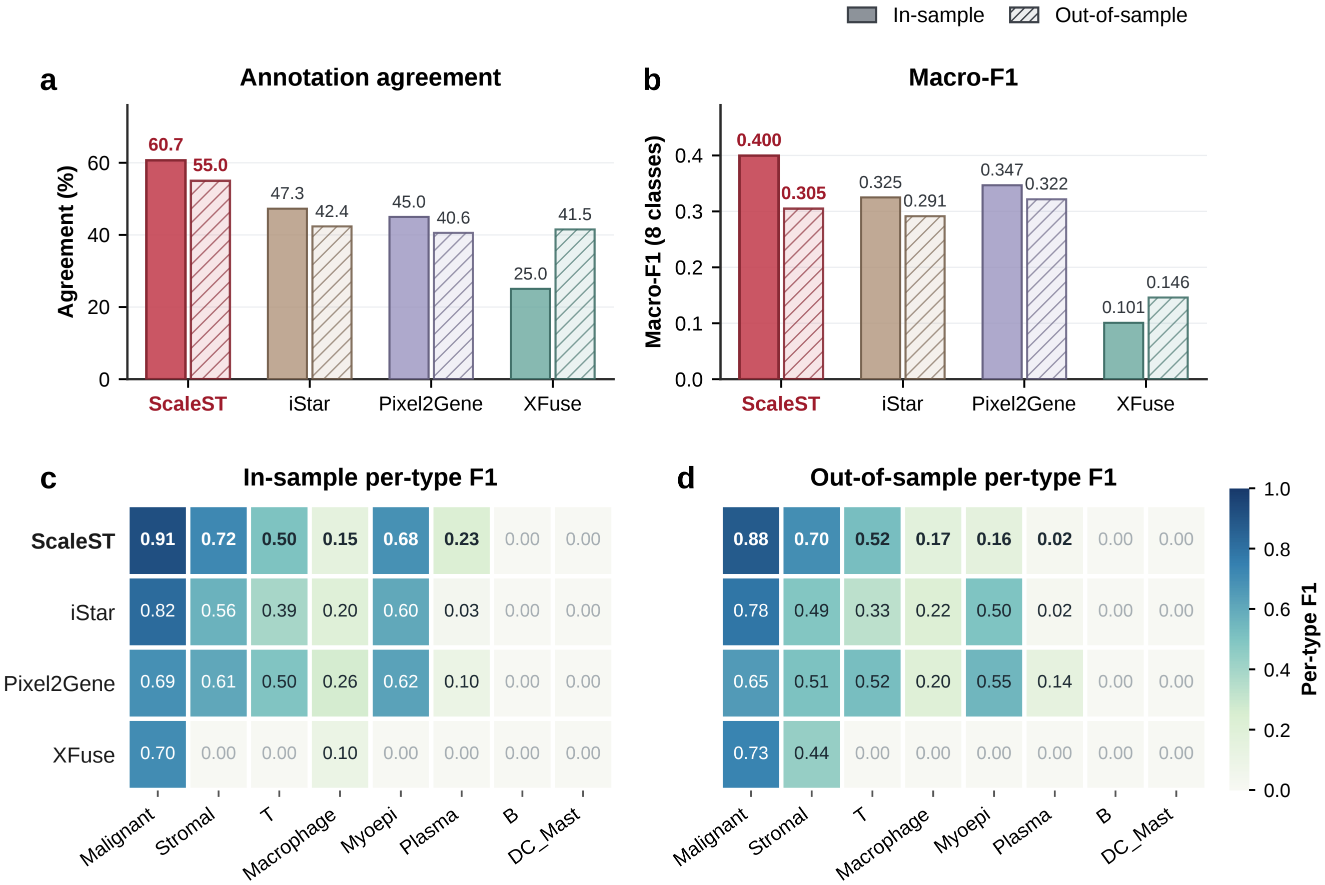


**Supplementary Fig. 2. HBC cell-type annotation under in-sample and out-of-sample protocols.** **a,b**, Overall agreement with measured-expression scClassify [1] labels and eight-class Macro-F1 in section S1R2 (solid: in-sample; hatched: out-of-sample; unassigned predictions count as errors). **c,d**, Per-type F1 scores across the eight reference classes ordered by reference abundance under in-sample (**c**) and out-of-sample (**d**) protocols. `DC_Mast`, combined dendritic/mast cell class.

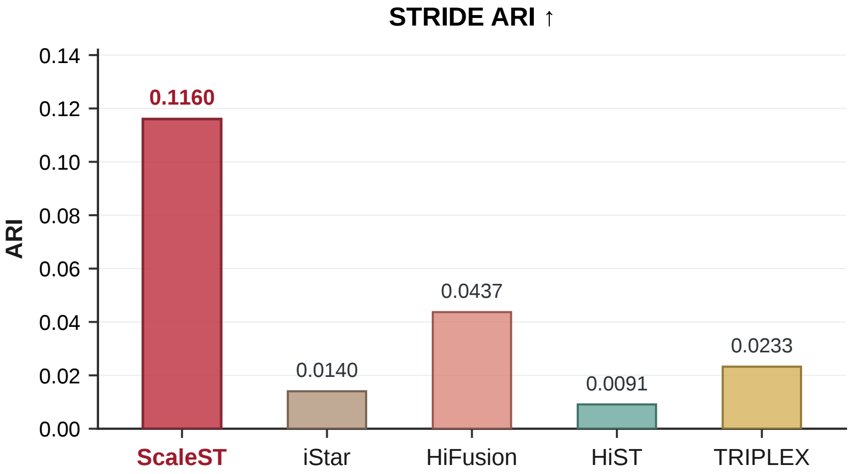


**Supplementary Fig. 3. Agreement of spatial domains inferred from cell-type composition in cSCC.** Patient-macro adjusted Rand index (ARI) comparing spatial domains inferred from predicted versus measured STRIDE cell-type proportions (five cell types with neighborhood features).

### Supplementary Tables

**Supplementary Table 1. Summary of spatial transcriptomics cohorts and evaluation protocols.**

| Cohort | Tissue / Platform | Task | Patients | Sections | Spots / Bins | Gene panel | Evaluation split |
|---|---|---|---:|---:|---:|---|---|
| HER2ST [2] | Breast cancer / ST | Spot | 8 | 36 | 13,620 spots | HVG1000 | 8-fold LPO |
| STNet [3] | Breast cancer / ST | Spot | 23 | 68 | 30,655 spots | HVG1000 | 8-fold patient-grouped |
| cSCC [4] | Cutaneous SCC / ST | Spot | 4 | 12 | 8,671 spots | HVG1000 | 4-fold LPO |
| HBC [5] | Breast cancer / Xenium | SR | 1 | 2 | 8,227 pseudo-spots† | HBC313 | S1R2 in-sample; S1R1→S1R2 |

†Xenium-derived pseudo-Visium spots (55 $\mu$m diameter, 100 $\mu$m pitch). LPO, leave-one-patient-out; SCC, squamous cell carcinoma; SR, super-resolution.

**Supplementary Table 2. Complete HVG1000 spot evaluation on HER2ST.**

| Method | $PCC_{ALL}$↑ | $PCC_{SVG}$↑ | Spearman↑ | MAE↓ | MSE↓ | RMSE↓ |
|---|---|---|---|---|---|---|
| ST-Net | 0.1468±0.0970 | 0.1646±0.0898 | 0.1457±0.1003 | 0.5239±0.0544 | 0.5290±0.1401 | 0.6078±0.0632 |
| EGN | 0.1652±0.1110 | 0.1989±0.0814 | 0.1649±0.1153 | 0.5910±0.0430 | 0.7409±0.0956 | 0.6816±0.0371 |
| BLEEP | 0.1029±0.0931 | 0.1129±0.0802 | 0.0993±0.0875 | 0.5287±0.0738 | 0.6063±0.1539 | 0.6466±0.0761 |
| iStar | 0.0918±0.0962 | 0.1176±0.0800 | 0.0892±0.0923 | 0.5201±0.0615 | 0.5702±0.1221 | 0.6380±0.0659 |
| IGI-DL | 0.1215±0.1019 | 0.1252±0.0901 | 0.1233±0.1033 | 0.5136±0.0415 | 0.5346±0.0894 | 0.6160±0.0440 |
| TRIPLEX | 0.1936±0.1367 | 0.2438±0.1184 | 0.1846±0.1289 | 0.4865±0.0605 | 0.4983±0.1060 | 0.5836±0.0553 |
| mclSTExp | 0.1227±0.1111 | 0.1463±0.1016 | 0.1190±0.1078 | 0.5031±0.0587 | 0.5148±0.1415 | 0.5992±0.0653 |
| MERGE | 0.1403±0.1385 | 0.1885±0.1072 | 0.1328±0.1286 | 0.4930±0.0594 | 0.5060±0.1325 | 0.5893±0.0642 |
| STFlow | 0.1716±0.1372 | 0.1993±0.1085 | 0.1652±0.1230 | 0.4922±0.0580 | 0.4974±0.1050 | 0.5927±0.0605 |
| HiST | 0.1952±0.1518 | 0.1991±0.1459 | 0.1877±0.1363 | 0.5266±0.0744 | 0.5294±0.1209 | 0.6119±0.0732 |
| HiFusion | 0.1678±0.0888 | 0.1510±0.0536 | 0.1627±0.0807 | 0.5487±0.0676 | 0.6216±0.2649 | 0.6434±0.0809 |
| Path2Space | 0.0929±0.1022 | 0.1414±0.0823 | 0.0914±0.1056 | 0.5064±0.0449 | 0.5015±0.0960 | 0.6007±0.0492 |
| **ScaleST** | **0.2267±0.1455** | **0.2942±0.1137** | **0.2178±0.1346** | **0.4649±0.0560** | **0.4468±0.1033** | **0.5564±0.0584** |

Values are outer-fold means ± s.d. $PCC_{SVG}$ is evaluated on the cohort-defined SVG100 subset (Methods). Bold denotes the best mean per column.

**Supplementary Table 3. Complete HVG1000 spot evaluation on STNet.**

| Method | $PCC_{ALL}$↑ | $PCC_{SVG}$↑ | Spearman↑ | MAE↓ | MSE↓ | RMSE↓ |
|---|---|---|---|---|---|---|
| ST-Net | 0.1095±0.0448 | 0.1186±0.0238 | 0.1069±0.0428 | 0.4853±0.0204 | 0.4460±0.0372 | 0.5704±0.0225 |
| EGN | 0.1183±0.0462 | 0.1622±0.0418 | 0.1153±0.0442 | 0.5519±0.0225 | 0.5665±0.0412 | 0.6369±0.0207 |
| BLEEP | 0.0700±0.0353 | 0.0898±0.0281 | 0.0708±0.0354 | 0.5238±0.0174 | 0.5639±0.0356 | 0.6389±0.0181 |
| iStar | 0.0657±0.0423 | 0.0916±0.0347 | 0.0660±0.0425 | 0.5168±0.0204 | 0.5413±0.0411 | 0.6299±0.0230 |
| IGI-DL | 0.0810±0.0359 | 0.0915±0.0262 | 0.0824±0.0383 | 0.5027±0.0228 | 0.5007±0.0327 | 0.6006±0.0235 |
| TRIPLEX | 0.1181±0.0507 | 0.1909±0.0519 | 0.1145±0.0505 | 0.4986±0.0254 | 0.4919±0.0523 | 0.5969±0.0243 |
| mclSTExp | 0.0894±0.0443 | 0.1195±0.0378 | 0.0891±0.0442 | 0.4931±0.0196 | 0.4773±0.0383 | 0.5905±0.0208 |
| MERGE | 0.1007±0.0520 | 0.1418±0.0549 | 0.0968±0.0514 | 0.5023±0.0219 | 0.4912±0.0485 | 0.5963±0.0227 |
| STFlow | 0.0901±0.0404 | 0.1169±0.0363 | 0.0896±0.0414 | 0.5143±0.0099 | 0.5250±0.0138 | 0.6130±0.0146 |
| HiST | 0.1402±0.0540 | 0.1496±0.0375 | 0.1365±0.0511 | **0.4743±0.0168** | **0.4385±0.0308** | **0.5605±0.0186** |
| HiFusion | 0.1226±0.0551 | 0.1691±0.0576 | 0.1208±0.0524 | 0.4880±0.0188 | 0.4518±0.0317 | 0.5741±0.0208 |
| Path2Space | 0.0791±0.0340 | 0.1210±0.0334 | 0.0792±0.0370 | 0.4850±0.0176 | 0.4531±0.0354 | 0.5777±0.0186 |
| **ScaleST** | **0.1604±0.0492** | **0.2338±0.0619** | **0.1566±0.0472** | 0.4789±0.0267 | 0.4580±0.0443 | 0.5731±0.0250 |

Metric definitions and conventions follow Supplementary Table 2.

**Supplementary Table 4. Complete HVG1000 spot evaluation on cSCC.**

| Method | $PCC_{ALL}$↑ | $PCC_{SVG}$↑ | Spearman↑ | MAE↓ | MSE↓ | RMSE↓ |
|---|---|---|---|---|---|---|
| ST-Net | 0.1396±0.0924 | 0.1687±0.0873 | 0.1544±0.0951 | 0.5233±0.0398 | 0.4935±0.0842 | 0.6135±0.0637 |
| EGN | 0.1789±0.0860 | 0.2146±0.1094 | 0.1932±0.0902 | 0.4935±0.0622 | 0.5364±0.1029 | 0.6171±0.0772 |
| BLEEP | 0.1015±0.0613 | 0.1363±0.0674 | 0.1105±0.0656 | 0.5240±0.0732 | 0.5795±0.1506 | 0.6530±0.0919 |
| iStar | 0.1241±0.0531 | 0.1663±0.0679 | 0.1324±0.0528 | 0.5498±0.0395 | 0.6018±0.0482 | 0.6817±0.0461 |
| IGI-DL | 0.1280±0.0365 | 0.1466±0.0531 | 0.1425±0.0404 | 0.5448±0.0458 | 0.5583±0.0833 | 0.6570±0.0582 |
| TRIPLEX | 0.2082±0.0725 | 0.2897±0.0835 | 0.2156±0.0735 | 0.5507±0.0745 | 0.5958±0.1030 | 0.6679±0.0741 |
| mclSTExp | 0.1529±0.0804 | 0.1917±0.0604 | 0.1632±0.0811 | 0.5185±0.0260 | 0.4932±0.0623 | 0.6153±0.0472 |
| MERGE | 0.1798±0.0640 | 0.2676±0.0787 | 0.1865±0.0626 | 0.5254±0.0693 | 0.5396±0.0769 | 0.6449±0.0619 |
| STFlow | 0.2199±0.0830 | 0.3086±0.1145 | 0.2301±0.0901 | 0.5523±0.1153 | 0.5795±0.1474 | 0.6758±0.1043 |
| HiST | 0.1759±0.0675 | 0.1774±0.0395 | 0.1900±0.0672 | 0.5263±0.0416 | 0.5062±0.0527 | 0.6294±0.0441 |
| HiFusion | 0.1832±0.0968 | 0.2275±0.0802 | 0.1951±0.1007 | **0.4873±0.0346** | **0.4702±0.0448** | **0.6003±0.0382** |
| Path2Space | 0.1871±0.0726 | 0.2291±0.0760 | 0.1910±0.0696 | 0.5368±0.0350 | 0.5137±0.0528 | 0.6388±0.0425 |
| **ScaleST** | **0.2527±0.0649** | **0.3342±0.0927** | **0.2658±0.0700** | 0.4923±0.0657 | 0.4858±0.0507 | 0.6123±0.0557 |

Metric definitions and conventions follow Supplementary Table 2.

**Supplementary Table 5. HBC313 dense expression evaluation on each method's valid tissue region.**

| Protocol | Method | PCC↑ | Spearman↑ | SSIM↑ | MAE↓ | MSE↓ | RMSE↓ |
|---|---|---|---|---|---|---|---|
| In-sample | **ScaleST** | 0.3978 | 0.3885 | **0.5364** | 0.0773 | 0.0278 | 0.1529 |
| In-sample | iStar [6] | **0.4015** | **0.4026** | 0.2774 | 0.1498 | 0.0487 | 0.2051 |
| In-sample | Pixel2Gene [7] | 0.3662 | 0.3590 | 0.2679 | 0.1071 | 0.0293 | 0.1577 |
| In-sample | XFuse [8] | 0.2060 | 0.2097 | 0.2280 | **0.0574** | **0.0092** | **0.0938** |
| Out-of-sample | **ScaleST** | **0.3750** | **0.3647** | **0.4963** | **0.0785** | **0.0286** | **0.1602** |
| Out-of-sample | iStar | 0.3506 | 0.3507 | 0.2258 | 0.1767 | 0.0641 | 0.2348 |
| Out-of-sample | Pixel2Gene | 0.3098 | 0.3116 | 0.2011 | 0.1345 | 0.0390 | 0.1837 |
| Out-of-sample | XFuse | 0.2273 | 0.2111 | 0.1372 | 0.1132 | 0.0290 | 0.1688 |

Values are means across 313 genes; bold denotes the best value per protocol.

**Supplementary Table 6. HBC downstream spatial-domain and cell-type annotation evaluation.** **A**, Expression-derived spatial domains versus Xenium clusters in S1R1 and S1R2. **B**, S1R2 cell-type annotation under in-sample and out-of-sample protocols.

**A HBC spatial-domain evaluation**

| Section | Method | ARI↑ | NMI↑ | Matched agreement↑ | Macro-Dice↑ |
|---|---|---|---|---|---|
| S1R1 | **ScaleST** | **0.4014** | **0.5301** | **0.5813** | **0.5441** |
| S1R1 | iStar | 0.3309 | 0.4505 | 0.5332 | 0.5040 |
| S1R1 | Pixel2Gene | 0.2794 | 0.4457 | 0.4204 | 0.3962 |
| S1R1 | XFuse | 0.2280 | 0.3332 | 0.4011 | 0.3726 |
| S1R2 | **ScaleST** | **0.4035** | **0.5170** | **0.5836** | **0.5386** |
| S1R2 | iStar | 0.3064 | 0.4159 | 0.5192 | 0.4818 |
| S1R2 | Pixel2Gene | 0.2675 | 0.4132 | 0.4552 | 0.3986 |
| S1R2 | XFuse | 0.2640 | 0.3679 | 0.4077 | 0.3563 |

**B HBC cell-type annotation**

| Protocol | Method | Agreement (%)↑ | Macro-F1↑ | Assigned (%)↑ |
|---|---|---|---|---|
| In-sample | **ScaleST** | **60.68** | **0.3997** | **76.65** |
| In-sample | iStar | 47.27 | 0.3250 | 65.61 |
| In-sample | Pixel2Gene | 44.99 | 0.3467 | 63.25 |
| In-sample | XFuse | 25.04 | 0.1007 | 45.63 |
| Out-of-sample | **ScaleST** | **55.01** | 0.3049 | 71.03 |
| Out-of-sample | iStar | 42.37 | 0.2914 | 66.21 |
| Out-of-sample | Pixel2Gene | 40.57 | **0.3216** | 61.76 |
| Out-of-sample | XFuse | 41.52 | 0.1460 | **87.60** |

In A, matched agreement uses optimal cluster correspondence. In B, predicted labels are compared against measured-expression scClassify [1] annotations; unassigned predictions count as errors, and Assigned denotes the assigned fraction. Bold denotes the best value per section or protocol.

**Supplementary Table 7. Complete resolution-specific postprocessing ablation across cohorts.** Spot prediction compares Raw and Gaussian KNN smoothing; super-resolution (SR) compares Raw and OOF Q98 background suppression.

| Task | Dataset | Variant | $PCC_{ALL}$↑ | $PCC_{SVG}$↑ | Spearman↑ | MAE↓ | MSE↓ | RMSE↓ | SSIM↑ |
|---|---|---|---|---|---|---|---|---|---|
| Spot | cSCC | Raw | 0.2462 | 0.3207 | 0.2627 | 0.4925 | 0.4933 | 0.6168 | — |
| Spot | cSCC | **+ Gaussian KNN** | **0.2527** | **0.3342** | **0.2658** | **0.4923** | **0.4858** | **0.6123** | — |
| Spot | HER2ST | Raw | 0.2199 | 0.2826 | 0.2118 | 0.4679 | 0.4550 | 0.5622 | — |
| Spot | HER2ST | **+ Gaussian KNN** | **0.2267** | **0.2942** | **0.2178** | **0.4649** | **0.4468** | **0.5564** | — |
| Spot | STNet | Raw | 0.1546 | 0.2252 | 0.1521 | 0.4828 | 0.4681 | 0.5799 | — |
| Spot | STNet | **+ Gaussian KNN** | **0.1604** | **0.2338** | **0.1566** | **0.4789** | **0.4580** | **0.5731** | — |
| SR | HBC313 (In-sample) | Raw | **0.4177** | — | **0.4140** | 0.1394 | 0.0370 | 0.1797 | 0.1712 |
| SR | HBC313 (In-sample) | **+ OOF Q98** | 0.3978 | — | 0.3885 | **0.0773** | **0.0278** | **0.1529** | **0.5364** |
| SR | HBC313 (Out-of-sample) | Raw | **0.3926** | — | **0.3805** | 0.1547 | 0.0409 | 0.1933 | 0.1473 |
| SR | HBC313 (Out-of-sample) | **+ OOF Q98** | 0.3750 | — | 0.3647 | **0.0785** | **0.0286** | **0.1602** | **0.4963** |

Bold denotes the better value within each pair; —, not applicable.

### Supplementary References


[1] Yingxin Lin, Yue Cao, Hani Jieun Kim, Agus Salim, Terence P. Speed, David M. Lin, Pengyi Yang, and Jean Yee Hwa Yang. scClassify: sample size estimation and multiscale classification of cells using single and multiple reference. *Molecular Systems Biology*, 16(6):e9389, 2020. doi: 10.15252/msb.20199389.

[2] Alma Andersson, Ludvig Larsson, Linnea Stenbeck, et al. Spatial deconvolution of HER2-positive breast cancer delineates tumor-associated cell type interactions. *Nature Communications*, 12:6012, 2021. doi: 10.1038/s41467-021-26271-2.

[3] Bryan He, Ludvig Bergenstråhle, Linnea Stenbeck, et al. Integrating spatial gene expression and breast tumour morphology via deep learning. *Nature Biomedical Engineering*, 4(8):827–834, 2020. doi: 10.1038/s41551-020-0578-x.

[4] Andrew L. Ji, Adam J. Rubin, Kim Thrane, et al. Multimodal analysis of composition and spatial architecture in human squamous cell carcinoma. *Cell*, 182(2):497–514.e22, 2020. doi: 10.1016/j.cell.2020.05.039.

[5] Amanda Janesick, Robert Shelansky, Andrew D. Gottscho, et al. High resolution mapping of the tumor microenvironment using integrated single-cell, spatial and in situ analysis. *Nature Communications*, 14:8353, 2023. doi: 10.1038/s41467-023-43458-x.

[6] Daiwei Zhang, Amelia Schroeder, Hanying Yan, et al. Inferring super-resolution tissue architecture by integrating spatial transcriptomics with histology. *Nature Biotechnology*, 42:1372–1377, 2024. doi: 10.1038/s41587-023-02019-9.

[7] Sicong Yao, Amelia Schroeder, Shunzhou Jiang, Soyoung Im, Jeong Hwan Park, Bernhard Dumoulin, Tae Hyun Hwang, Katalin Susztak, and Mingyao Li. Pixel2Gene enables histology-guided reconstruction and prediction of spatial gene expression. *bioRxiv*, 2026. doi: 10.64898/2026.02.21.707168.

[8] Ludvig Bergenstråhle, Bryan He, Joseph Bergenstråhle, et al. Super-resolved spatial transcriptomics by deep data fusion. *Nature Biotechnology*, 40(4):476–479, 2022. doi: 10.1038/s41587-021-01075-3.
